# Firing of human dorsal root ganglion neurons driven by voltage-dependent calcium channels

**DOI:** 10.64898/2026.12.08.772340

**Authors:** Robert G. Stewart, Tomás Osorno, Akie Fujita, Sooyeon Jo, Matthew F. Collie, Matthew L. Rook, Alyssa Ferraiuolo, Keerthana Natarajan, Joseph B. Lesnak, Kevin Carlin, Theodore J. Price, Bruce P. Bean

## Abstract

Primary pain-sensing neurons (nociceptors) express both Nav1.7 and Nav1.8 voltage-dependent sodium channels, and both have been pharmacological targets for developing drugs for non-opioid pain treatment. In studies on human nociceptors, selective Nav1.7 and Nav1.8 inhibitors reduce but usually do not abolish excitability when applied individually, which may help account for their limited clinical efficacy. We explored the excitability of human dorsal root ganglion neurons with combined inhibition of Nav1.8 and Nav1.7 channels. Surprisingly, many neurons could continue to fire action potentials in high concentrations of the Nav1.8 inhibitor suzetrigine combined with the Nav1.7 inhibitor AM-2099 or tetrodotoxin. We found that the firing remaining with sodium channel inhibitors could be eliminated by decreasing external calcium or by applying the calcium channel inhibitors nimodipine and ω-conotoxin-GVIA. In most neurons, firing remaining in suzetrigine could be blocked by combining suzetrigine with nimodipine, suggesting that combining calcium channel inhibition with Nav1.8 inhibition could be an effective clinical strategy for improved pain relief.

## Introduction

One approach to treating pain is to reduce electrical excitability of the neurons that initiate pain signaling (nociceptors). In local anesthesia, pain perception can be completely blocked by inhibiting action potential generation or propagation by local application of compounds that inhibit voltage-dependent sodium channels. The challenge in applying this approach for development of orally-available drugs is to selectively reduce excitability of pain-sensing neurons with minimal disruption of the excitability of other neurons mediating cognition, other senses, or autonomic regulation.

Research on the neurobiology of nociceptors has identified two promising targets for selectively inhibiting the electrical excitability of pain-sensing neurons, Nav1.7 and Nav1.8 voltage-dependent sodium channels^1–3^. Nav1.7 channels are widely expressed in peripheral neurons^4,5^, with little expression in central neurons except olfactory neurons^6^. The discovery of loss-of-function mutations of Nav1.7 channels in humans who have congenital insensitivity to pain^7,8^ led to extensive efforts to develop Nav1.7 inhibitors. However, the first clinical trials of Nav1.7 channel inhibitors were disappointing^9,10^, leading to the abandonment of many Nav1.7 inhibitor programs^1,11–13^. In addition, both pre-clinical and human studies found that administration of Nav1.7 inhibitors could produce an acute reduction of blood pressure^14–17^, likely reflecting the fact that Nav1.7 channels are expressed in autonomic neurons as well as nociceptors^18,19^. Interestingly, however, humans with Nav1.7 loss-of-function mutations do not typically have obvious impairment of autonomic function^20,21^, raising the possibility of compensatory mechanisms with longer-term inhibition of Nav1.7 channels.

In addition to Nav1.7 channels, nociceptors express Nav1.8 channels^4,22–25^, which have little or no expression in most other kinds of neurons. A highly selective Nav1.8 inhibitor, suzetrigine^26,27^, was sufficiently effective in clinical trials^26^ to be FDA approved for treating acute pain. However, the relief of acute post-operative by suzetrigine was far from complete and efficacy against chronic or neuropathic pain has so far not been demonstrated.

The presence of both Nav1.7 and Nav1.8 channels in nociceptors may explain the limited clinical efficacy of inhibiting either channel. Consistent with this, inhibiting either channel alone reduces but usually does not abolish action potential firing in dorsal root ganglion neurons from human donors^27–32^. The goal of the experiments reported here was to test the effect of combined Nav1.8 and Nav1.7 inhibition on the excitability of human DGR neurons. We were surprised to find that many neurons could continue to fire action potentials when suzetrigine was combined with a Nav1.7 inhibitor or even with tetrodotoxin, which inhibits an additional component of sodium current present in some neurons. Further experiments showed that the firing in the presence of sodium channel inhibitors was generated by voltage-dependent calcium channels.

## Results

Figure 1 shows the results of experiments testing the effect of cumulative application of suzetrigine at 30 nM (about 75 times the IC_50_ for inhibiting Nav1.8 channels at 37 °C^28^) and the Nav1.7 inhibitor AM-2099^33^ at 1 µM (about 9 times the IC_50_ at 37 °C), using a ramped current injection stimulation protocol that enables a rapid assay of excitability. As in previous results using current steps^28^, suzetrigine alone usually reduced the maximum number of action potentials a cell could fire in response to current injections (Figure 1A, B, C) but most neurons (26 of 37 tested with 30 nM suzetrigine, 66 of 116 tested with 100 nM suzetrigine) could still fire action potentials after inhibition of Nav1.8 channels. We were surprised to find that the firing remaining in cells with Nav1.8 channels inhibited was generally very little affected by adding the Nav1.7 inhibitor AM-2099 at 1 µM (in the continuing presence of suzetrigine): of cells that continued to fire action potentials in 30 nM suzetrigine, 18 of 18 cells continued to fire at least one action potential in the combined presence of suzetrigine and AM-2099, and 16 of the 18 cells could fire five or more action potentials in response to a 1-s ramp of current after adding AM-2099 to suzetrigine, generally with only small changes in the maximum number of action potentials (Figure 1D).

**Figure 1.**
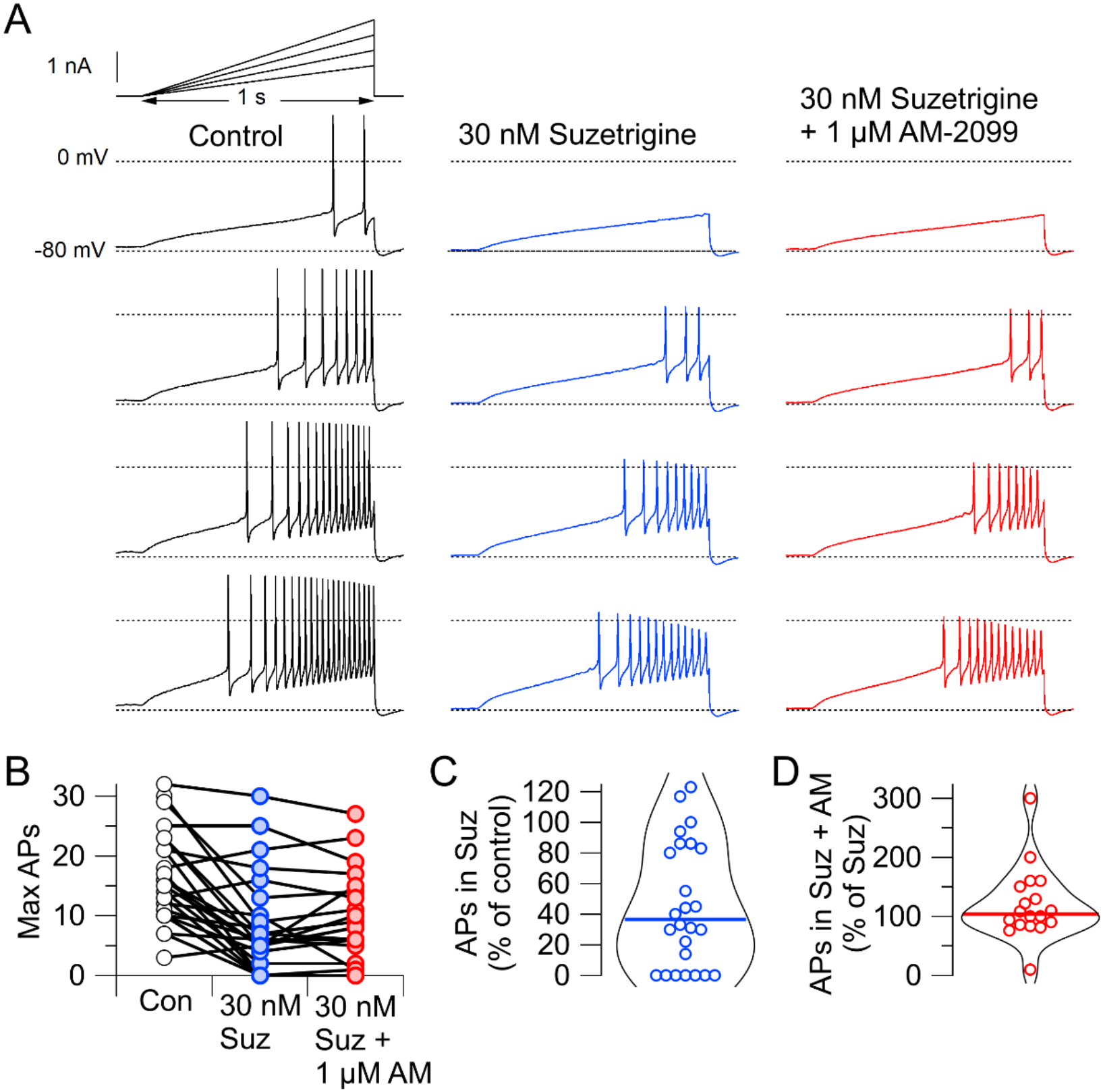
Combined inhibition of Nav1.7 and Nav1.8 channels often fails to inhibit repetitive firing in human capsaicin-sensitive DRG neurons studied at 37 °C. A, Firing evoked by ramp current injections in a capsaicin-sensitive human DRG neuron in control (left column), after application of 30 nM suzetrigine (middle column), and after application of 1 μM AM-2099 in the continuing presence of suzetrigine (right column). B, Collected results for maximum number of action potentials evoked by ramp current injections with application of 30 nM suzetrigine (Suz) followed by application of suzetrigine plus 1 μM AM-2099 (n=26 cells for application of suzetrigine, n=25 for cumulative addition of AM-2099). C, Collected results for effect of 30 nM suzetrigine on firing in this set of cells. Solid line is median (36.5 % of maximum number of action potentials in control). D, Collected results for effect of 1 μM AM-2099 (applied in the continuing presence of 30 nM suzetrigine) on action potential firing assayed in cells in which firing remained in 30 nM suzetrigine (n=18 cells). Solid line is median (104 % of maximum number of action potentials in suzetrigine.

In previous experiments, we found that some human DRG neurons have a third component of sodium current that is resistant to Nav1.7 inhibition but sensitive to inhibition by tetrodotoxin^28^. To test whether this component of sodium current accounts for the firing remaining with combined Nav1.8 and Nav1.7 inhibition, we did experiments in which tetrodotoxin was co-applied with suzetrigine. To reduce the possibility that maintained firing might result from a small fraction of Nav1.8 channels remaining unblocked even in high concentrations of suzetrigine, in this series of experiments we increased the concentration of suzetrigine to 100 nM, about 250 times the IC_50_. With combined application of suzetrigine and tetrodotoxin (Figure 2), a large fraction of neurons (18 of 22 neurons tested) continued to fire action potentials, and 11 of these cells could fire five or more action potentials during a 1-sec ramp of current.

**Figure 2.**
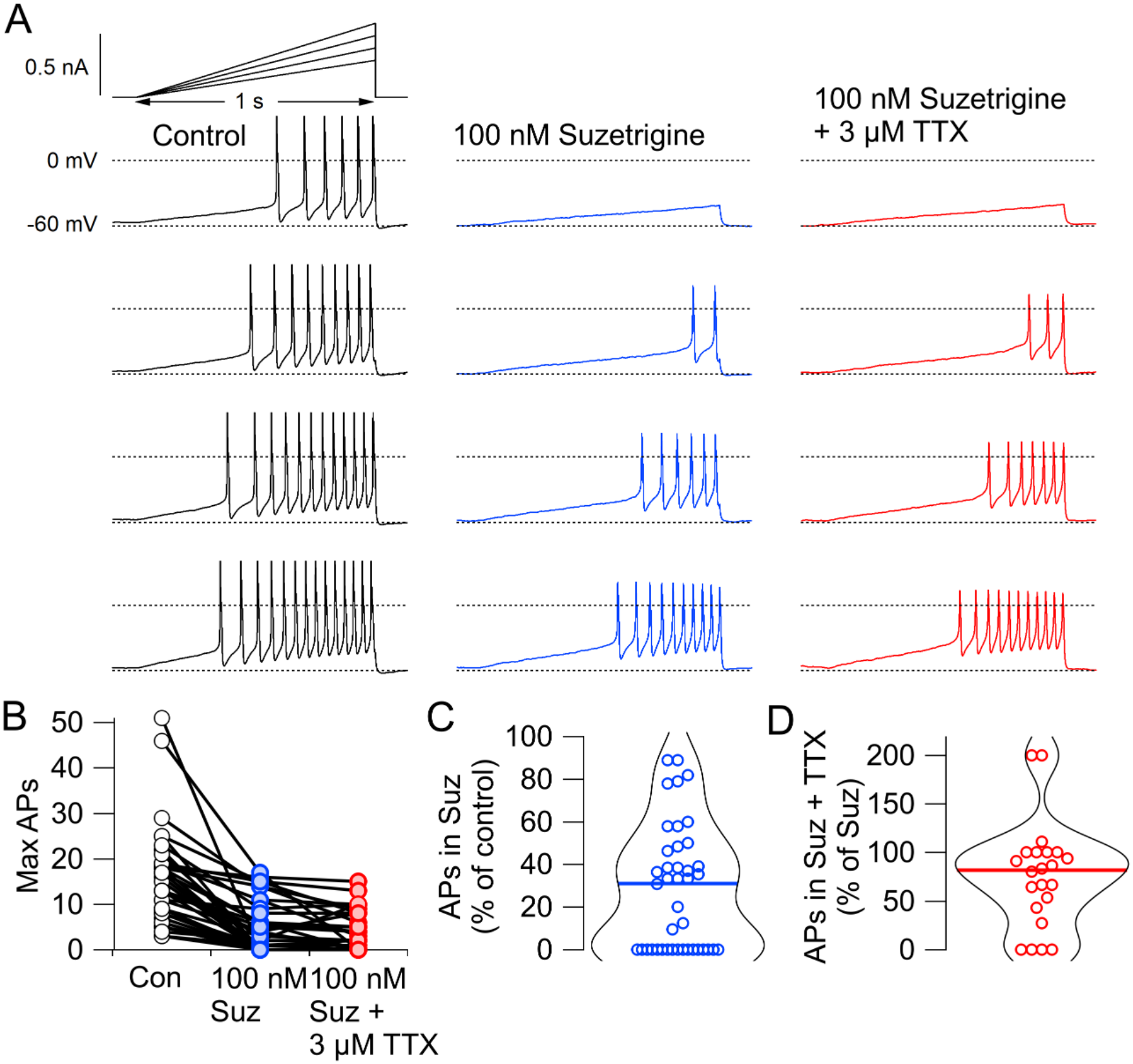
Nav1.8 inhibition followed by inhibition of all tetrodotoxin-sensitive sodium channels often fails to inhibit firing of human capsaicin-sensitive DRG neurons studied at 37 °C. A, Firing evoked by ramp current injections in a capsaicin-sensitive human DRG neuron in control (left column), after application of 100 nM suzetrigine (middle column), and after application of 3 μM tetrodotoxin (TTX) in the continuing presence of suzetrigine (right column). B, Collected results for maximum number of action potentials evoked by ramp current injections with application of 100 nM suzetrigine (n=41 cells) followed by application of suzetrigine plus 3 μM tetrodotoxin in cells in which firing remained in suzetrigine alone (n=22). C, Collected results for effect of 100 nM suzetrigine on firing in this set of cells. Solid line is median (30.8 % of maximum number of action potentials in control). D, Collected results for effect of 3 μM tetrodotoxin (applied in the continuing presence of 100 nM suzetrigine) on action potential firing assayed in cells in which firing remained in 100 nM suzetrigine (n=22 cells). Solid line is median (81.7 % of maximum number of action potentials in suzetrigine).

Because the combination of suzetrigine and tetrodotoxin is expected to inhibit all sodium current in the neurons at natural resting potentials, where tetrodotoxin-resistant Nav1.9 channels are inactivated under normal conditions^34^, we next tested the possibility that the firing remaining in these blockers is from voltage-dependent calcium currents. As in chick, rat and mouse DRG neurons^35–41^, total voltage-dependent calcium current in human DRG neurons is composed of components from multiple types of calcium channels^40,41^. Among these, components of current inhibited by nifedipine (L-type) and by ω-conotoxin GVIA (N-type) are particularly prominent in human DRG neurons^40^. We therefore tested whether a combination of L-type and N-type calcium channel inhibitors could inhibit the firing that remained after combined application of suzetrigine and tetrodotoxin. Figure 3A shows an example in which the firing remaining in suzetrigine and tetrodotoxin was completely abolished by application of 3 µM nimodipine and 1 µM ω-conotoxin GVIA (ω-CgTx). This result was typical: application of nimodipine and ω-CgTx in the presence of suzetrigine and tetrodotoxin completely inhibited firing in 13 of 19 cells in which firing remained in suzetrigine and tetrodotoxin.

**Figure 3.**
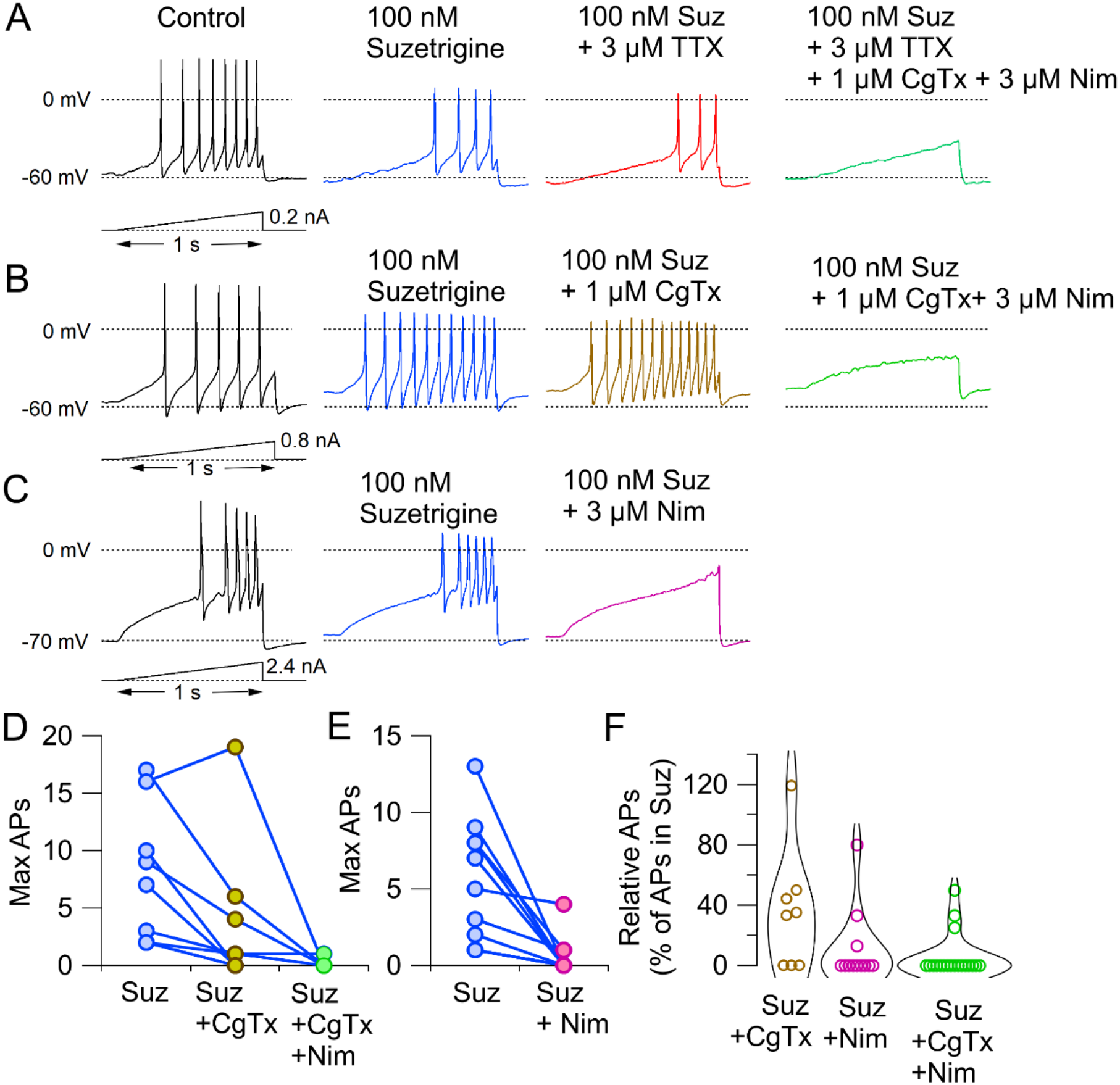
Inhibition of firing in human DRG neurons by combining Nav1.8 inhibition with calcium channel inhibition. A, Firing evoked by a ramp current injection in a capsaicin-sensitive human DRG neuron in control, after application of 100 nM suzetrigine, after application of 3 μM tetrodotoxin in the continuing presence of suzetrigine, and after application of 1 μM of ω-CgTx together with 3 μM nimodipine in the continuing presence of suzetrigine and tetrodotoxin. B, Firing evoked by a ramp current injection in a capsaicin-sensitive human DRG neuron in control, after application of 100 nM suzetrigine, after application of 1 μM ω-CgTx in the continuing presence of suzetrigine, and after application of 3 μM nimodipine in the continuing presence of the other inhibitors. C, Firing evoked by a ramp current injection in a capsaicin-sensitive human DRG neuron in control, after application of 100 nM suzetrigine, and after application of 3 μM nimodipine in the continuing presence of suzetrigine. D, Collected results for maximum number of action potentials evoked by ramp current injections with application of 100 nM suzetrigine followed by addition of 1 μM ω-CgTx (in cells in which firing remained in suzetrigine, n=8) and then cumulative addition of 3 μM nimodipine (in cells in which firing remained in suzetrigine plus ω-CgTx, n=5). E, Collected results for maximum number of action potentials evoked by ramp current injections with application of 100 nM suzetrigine followed by addition of 3 μM nimodipine, n=12. F, Collected results for effect of 1 μM CgTX (n=xx), 3 μM nimodipine (n=xx), or both (n=xx, including cells in which nimodipine or CgTX applied alone inhibited all firing), applied to cells that fired in 100 nM suzetrigine, in the continuing presence of suzetrigine.

Interestingly, inhibition of calcium channels by nimodipine and ω-CgTx could also effectively inhibit firing when applied in the presence of suzetrigine alone, without tetrodotoxin (Figure 3B-F). Adding 3 µM nimodipine and 1 µM ω-CgTx together with suzetrigine completely abolished firing in 16 of 19 cells where firing still occurred with suzetrigine alone (Figure 3B, F). Testing the calcium channel inhibitors separately, adding nimodipine to suzetrigine completely abolished firing in 9 of 12 neurons that fired in suzetrigine alone (Figure 3E-F), while adding ω-CgTx to suzetrigine abolished firing in 3 of 8 neurons that fired in suzetrigine alone (Figure 3F). The comparison suggests that the calcium channels responsible for promoting excitability in a background of Nav1.8 inhibition include both L-type and N-type calcium channels, with a dominant role of L-type channels.

Some forms of neuropathic pain likely involve on-going spontaneous repetitive firing of nociceptors associated with steady depolarization of the resting potential.^42–46^ We therefore examined effects of sodium channel and calcium channel inhibition when neurons were depolarized by steady injection of small depolarizing currents. Many neurons showed maintained repetitive firing when depolarized to the voltage range of -60 to -45 mV. In some neurons, this steady firing was inhibited by suzetrigine^29^. However, in a large fraction of neurons (29 of 53 neurons tested), steady firing continued even with a high concentration (100 nM) of suzetrigine (Figure 4). In neurons that continued firing in 100 nM suzetrigine, firing was reliably (6 of 6 neurons tested) eliminated by reducing external calcium from 1.5 mM to 0.2 mM (Figure 4A) applied in the continued presence of suzetrigine and by combined application of nimodipine and ω-CgTx in the continued presence of suzetrigine (8 of 8 neurons tested, Figure 4C). In these experiments with steady firing evoked by steady depolarization, adding nimodipine alone to suzetrigine was very effective (abolishing firing in 13 of 13 neurons tested, Figure 4E) while adding ω-CgTx alone to suzetrigine was usually less effective (abolishing firing in 2 of 10 neurons), suggesting a dominant role for L-type calcium channels in maintaining the steady firing in the presence of suzetrigine. This is similar to the dominant role of L-type channels seen in the experiments with ramp stimulation (Figure 3).

**Figure 4.**
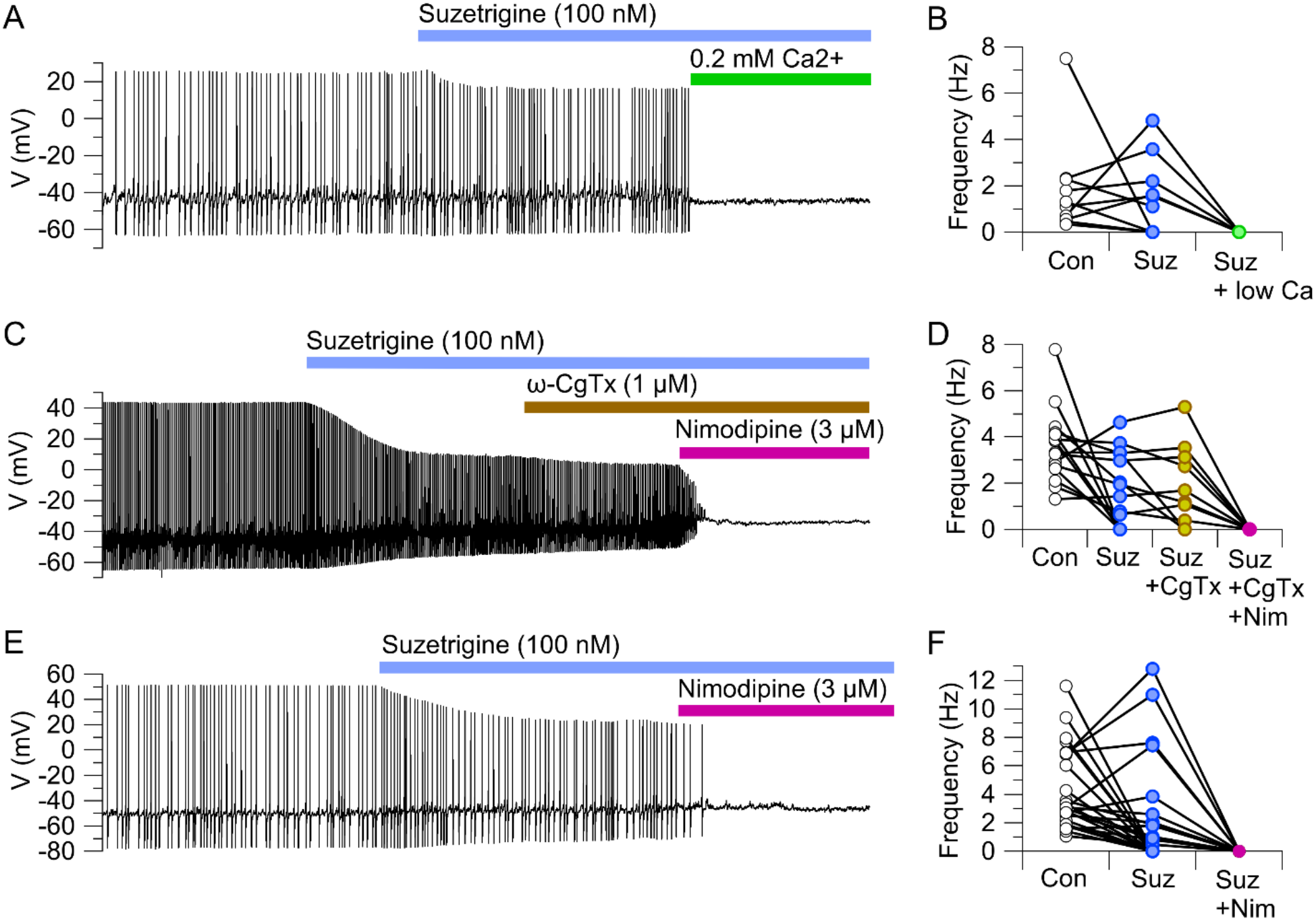
Inhibition of steady firing in human DRG neurons by combining Nav1.8 inhibition with calcium channel inhibition. A, Effect of reducing extracellular calcium from 1.5 mM to 0.2 mM on steady firing in a capsaicin-sensitive human DRG neuron evoked by injection of steady depolarizing current (+48 pA). B, Collected results for this experiment in 10 neurons. Firing remained after application of suzetrigine in 6 of the 10 neurons and reducing calcium then abolished firing in these 6 neurons. C, Effect of 100 nM suzetrigine followed by cumulative addition of 1 μM ω-CgTx and 3 μM nimodipine on steady firing in a capsaicin-sensitive human DRG neuron evoked by injection of steady depolarizing current (+100 pA). D, Collected results for this experiment in 15 neurons. Firing remained in 10 of the 15 neurons after suzetrigine; firing remained in 8 of these 10 after addition of ω-CgTx; cumulative addition of nimodipine blocked firing in all 8 of these neurons. E, Effect of 100 nM suzetrigine followed by 3 μM nimodipine (in the continuing presence of suzetrigine) on steady firing in a capsaicin-sensitive human DRG neuron evoked by injection of steady depolarizing current (+66 pA). F, Collected results for this experiment in 26 neurons, 13 of which continued firing in 100 nM suzetrigine and were then exposed to 100 nM suzetrigine plus 3 µM nimodipine, which abolished firing in all 13 neurons.

## Discussion

These results show that many capsaicin-sensitive human DRG neurons can continue to fire action potentials when suzetrigine is combined with a Nav1.7 inhibitor or even with tetrodotoxin and that action potentials can be generated by voltage-dependent calcium channels after sodium channel inhibition. The most striking result was that combining suzetrigine with calcium channel inhibition was very effective in inhibiting repetitive firing of the neurons even without other sodium channel inhibitors. This results raises the possibility that calcium channel inhibitors might combine with suzetrigine to provide more effective pain relief than suzetrigine alone. The dominant role of L-type calcium channels in generating repetitive firing that persists in suzetrigine is especially intriguing, because a variety of orally-available L-type calcium channel inhibitors, including nimodipine, are already in clinical use for treating high blood pressure, facilitating potential clinical tests combining Nav1.8 and L-type calcium channel inhibitors. It was striking that robust excitability remained in many neurons with combined Nav1.7 and Nav1.8 inhibition, while combining calcium channel inhibition, particularly inhibition of L-type calcium channels, with Nav1.8 channel inhibition was much more effective than adding Nav1.7 inhibition.

The ability of some human DRG neurons to fire action potentials dependent on voltage-dependent calcium channels after inhibition of voltage-dependent sodium channels is reminiscent of calcium channel-dependent action potential firing in midbrain dopamine neurons, where, interestingly, L-type calcium channels sensitive to nimodipine and other dihydropyridine calcium channels inhibitors also play a dominant role in such activity^47^. Epidemiological studies and meta-analyses have shown that dihydropyridine treatment for hypertension is associated with a reduced risk for Parkinson’s disease^47^. It would be interesting to examine whether there could be a correlation between dihydropyridine use and efficacy of suzetrigine or other Nav1.8 inhibitors to reduce pain of various kinds.

## Materials and Methods

### Human Dorsal Root Ganglia

Dorsal root ganglia were recovered from human organ donors through a collaboration with the Southwest Transplant Alliance in Dallas, Texas, and through the procurement network of the AnaBios Corporation. For the tissue procurement from the Southwest Transplant Alliance, human tissue procurement procedures were approved by the University of Texas at Dallas Institutional Review Board following protocol Legacy-MR-15-237. The Southwest Transplant Alliance obtains informed consent for research tissue donation from a donor’s first-person consent (driver’s license or legally binding document) or legal next of kin. The United Network for Organ Sharing approves all policies on donor screening and consent. The Southwest Transplant Alliance follows the standards and procedures established by the US Centers for Disease Control and are inspected biannually by the Department of Health and Human Services. Distribution of any pertinent donor medical information follows HIPAA regulations to protect privacy. The procurement network of AnaBios Corporation includes only United States-based Organ Procurement Organizations and Hospitals. Policies for donor screening and consent are those established by the United Network for Organ Sharing. Organizations supplying human tissues to AnaBios follow the standards and procedures established by the United States Centers for Disease Control and are inspected biannually by the Department of Health and Human Services. The distribution of donor medical information is in compliance with HIPAA regulations to protect donor privacy. All transfers of donor tissue to AnaBios are fully traceable and periodically reviewed by United States Federal authorities.

Surgically-recovered ganglia were placed in cold artificial cerebrospinal fluid or BrainBits Hibernate A media without calcium (Fisher Scientific,) supplemented with 1X N2 Supplement-A (Stemcell Technologies), 1X NeuroCult SM1 (Stemcell technologies), 1% penicillin/streptomycin (Thermo Fisher Scientific), 1X Glutamax (Thermo Scientific), 2 mM Sodium Pyruvate (Gibco), and 0.1% Bovine Serum Albumin (BSA; Biopharm) at 4°C^48,49^. The bulbs of the ganglia were exposed by trimming off connective tissue, fat, and nerve roots and diced into 3 mm x 3 mm sections that were placed in 5 mL of prewarmed (37 °C) digestion enzyme consisting of 1 mg/mL of Stemxyme I (Worthington Biochemical), 0.1 mg/mL of DNAse I (Worthington Biochemical), and 10 ng/mL of recombinant human β-NGF (R&D Systems) in Hepes-buffered saline solution without calcium and magnesium (Thermo Scientific). The tubes were placed in a 37 °C shaking water bath with light trituration every hour until the DRGs were dissociated (3.5-13 hours). Samples were filtered through a 100 µm mesh strainer (Corning) and the resultant cell suspension was gently layered over 3 mL of 10% BSA in HBSS in a 15 mL tube. The tubes were centrifuged at 900 g for 5 minutes at room temperature. The pellet was resuspended in 10 mL of pre-chilled Hibernate A media and stored at 4 °C. Cells in Hibernate A solution at 4°C were shipped overnight, packed in Styrofoam boxes with cold gel packs to maintain temperature close to 4°C during shipment. The suspension of neurons in cold Hibernate A solution enables good cell viability even with shipping^50^.

### Preparation of neurons

The neurons were plated on round 12 mm poly-D-lysine-treated coverslips placed in 24-well plates. Coverslips (Fisherbrand, Cat#12-545-80) were prepared by UV exposure for approximately 15-30 minutes and then incubated overnight at 4°C with 0.01 mg/mL poly-D-lysine diluted in sterile water. After trituration of the tissue, 60 µL of the sample was plated on each coverslip and incubated at 37°C (5% CO_2_) for 1-2 hours to allow the cells to settle and attach to the coverslip. Each well was then gently flooded with 1 mL of culture media consisting of BrainPhys media (Stemcell technologies, Cat. 05709), 1% penicillin/streptomycin, 1% GlutaMAX, 2% NeuroCult SM1 (Stemcell technologies, Cat 05711), 1% N-2 Supplement (Thermo Scientific, Cat # 17502048) and 2% Fetal Bovine Serum. Plates were housed in a 5% CO_2_ incubator set at 37°C for up to 6 days.

### Electrophysiology

For recording, coverslips were placed into the recording chamber containing about 2 mL of Tyrode’s solution. Recordings were made from cells in which glia had partially peeled off, enabling placement and sealing of the patch pipette. Prior to recording, if the cell was strongly adhered to the coverslip, an electrode with a blunt tip was used to scrape the surrounding area of the cell and gently maneuvered to ensure detachment from the coverslip. Both the “scraping” electrode and recording electrode were pulled from borosilicate capillaries (VWR International, Cat #53432-921) on a Sutter P-97 puller (Sutter Instruments).

Recordings were made using patch pipettes with resistances of 1.2-2.5 MΩ filled with a K-gluconate-based internal solution containing (in mM) 139.5 K-Gluconate, 1.6 MgCl_2_, 1 EGTA, 0.09 CaCl_2_, 9 HEPES, 14 creatine phosphate (Tris salt), 4 MgATP, 0.3 GTP (Tris salt), pH adjusted to 7.2 with KOH. Membrane potentials are corrected for a liquid junction potential of -13 mV between the internal solution and the Tyrode’s solution in which the current was zeroed before recording. Recordings were made with either an Axon Instruments Multiclamp 700B amplifier (Molecular Devices) controlled by pClamp9.2 software (Axon Instruments), filtered at 10 kHz with a low-pass Bessel filter, and digitized at 100 kHz by a Digidata 1322A data acquisition interface or a Sutter Instruments dPatch integrated amplifier/data acquisition system, with filtering at 10 kHz and digitization at 100 kHz. The shank of the electrode was wrapped with Parafilm (American National Can Company) in order to reduce capacitance and allow optimal series resistance compensation (bridge balance) of 60-80% without oscillation. Seals were obtained and the whole-cell configuration established with cells in room-temperature Tyrode’s solution consisting of 155 mM NaCl, 3.5 mM KCl, 1.5 mM CaCl_2_, 1 mM MgCl_2_, 10 mM HEPES, 10 mM glucose, pH adjusted to 7.4 with NaOH. After establishing whole-cell recording, cells were lifted off the bottom of the recording chamber and placed in front of an array of quartz flow pipes (250 µm internal diameter, 350 µm external diameter, Polymicro Technologies) attached with styrene butadiene glue (Amazing Goop, Eclectic Products) to an aluminum rod (1x1 cm) whose temperature was controlled by resistive heating elements and a feedback-controlled temperature controller (TC-344B; Warner Instruments). Solution changes were made (in < 1 second) by moving the cell between adjacent pipes. All recordings were made with temperature controlled at 37°C.

For the experiments reported in Figures 1-3, firing of neurons was stimulated by injection of 1-sec ramps of current of increasing size from the natural resting potential of the cell. Experiments were included in data sets for the effect of a compound only if the resting potential varied by less than 5 mV before and after application of the compound. For the experiments reported in Figure 4, steady firing was evoked by injection of a small steady depolarizing sufficient to evoke steady firing, usually with a mean membrane potential between -70 mV and -45 mV.

For experiments testing the effect of reducing external calcium, cells were moved from the standard Tyrode’s solution containing 1.5 mM CaCl_2_ and 1 mM CaCl_2_ to a solution containing 0.2 mM CaCl_2_, 5 mM MgCl_2_ 155 mM NaCl, 10 mM HEPES, 10 mM glucose, pH adjusted to 7.4 with NaOH.

Capsaicin sensitivity was tested at the end of the experiment by holding the cell at -70 mV in voltage clamp and briefly applying 1 µM capsaicin and data were used only from capsaicin-sensitive neurons, which comprised ∼95% of the neurons that survived to the point of being tested with capsaicin.

### Drugs

The synthesis of the active enantiomer of suzetrigine (98.9 % purity) was previously described^51^; stocks were prepared at 10 mM in DMSO and aliquoted and frozen at -20°C. AM-2099 (Marx et al., 2016) was purchased from MedChemExpress (AM-2099: Catalog HY-100727, 98.4% purity). Stock solutions were prepared at 10 mM in DMSO, aliquoted, and frozen at -20°C. Capsaicin stock was prepared at 1 mM from powder in DMSO and stored at room temperature. All external control solutions contained concentrations of DMSO to match those in the drug-containing solutions. All external solutions contained 1 mg/mL Pluronic PF-68 (Sigma).

### Data analysis and statistics

Data in the form of recorded membrane voltage and current was displayed and analyzed using Igor Pro 6, 8 or 9 (Wavemetrics, Lake Oswego, OR), using DataAccess (Bruxton Software) to read pClamp files into Igor Pro. Action potentials were defined using a criteria of action potential peak >-20 mV and height >30 mV.

## Funding Statement

J.B.L. discloses funding from National Institutes of Health’s National Institute of Neurological Disorders and Stroke (F32NS134563).

K.C. discloses funding from the AnaBios Corporation.

T.J.P. discloses funding from National Institutes of Health’s National Institute of Neurological Disorders and Stroke (U19 NS130608).

B.P.B. discloses funding from National Institutes of Health’s National Institute of Neurological Disorders and Stroke (R35 NS127216).

## Competing Interests

R.G.S. and B.P.B. are inventors on a provisional patent application related to the technology/findings described in this manuscript. The remaining authors declare no competing interests.

## Notes

### Competing Interest Statement

The authors have declared no competing interest.

## References

1. Alsaloum, M., Higerd, G. P., Effraim, P. R. & Waxman, S. G. Status of peripheral sodium channel blockers for non-addictive pain treatment. Nat. Rev. Neurol. 16, 689–705 (2020).

2. Bennett, D. L., Clark, A. J., Huang, J., Waxman, S. G. & Dib-Hajj, S. D. The Role of Voltage-Gated Sodium Channels in Pain Signaling. Physiol. Rev. 99, 1079–1151 (2019).

3. Alsaloum, M. et al. Voltage-gated sodium channels in excitable cells as drug targets. Nat. Rev. Drug Discov. 10.1038/s41573-024-01108-x (2025) doi:10.1038/s41573-024-01108-x.

4. Sangameswaran, L. et al. Structure and function of a novel voltage-gated, tetrodotoxin-resistant sodium channel specific to sensory neurons. J. Biol. Chem. 271, 5953–5956 (1996).

5. Toledo-Aral, J. J. et al. Identification of PN1, a predominant voltage-dependent sodium channel expressed principally in peripheral neurons. Proc. Natl. Acad. Sci. U. S. A. 94, 1527–1532 (1997).

6. Ahn, H.-S. et al. Nav1.7 is the predominant sodium channel in rodent olfactory sensory neurons. Mol. Pain 7, 32 (2011).

7. Cox, J. J. et al. Congenital insensitivity to pain: novel SCN9A missense and in-frame deletion mutations. Hum. Mutat. 31, 1670 (2010).

8. Goldberg, Y. P. et al. Loss-of-function mutations in the Nav1.7 gene underlie congenital indifference to pain in multiple human populations. Clin. Genet. 71, 311–319 (2007).

9. McDonnell, A. et al. Efficacy of the Nav1.7 blocker PF-05089771 in a randomised, placebo-controlled, double-blind clinical study in subjects with painful diabetic peripheral neuropathy. Pain 159, 1465–1476 (2018).

10. Siebenga, P. et al. Lack of Detection of the Analgesic Properties of PF-05089771, a Selective Na(v) 1.7 Inhibitor, Using a Battery of Pain Models in Healthy Subjects. Clin. Transl. Sci. 13, 318–324 (2020).

11. Eagles, D. A., Chow, C. Y. & King, G. F. Fifteen years of Na(V) 1.7 channels as an analgesic target: Why has excellent in vitro pharmacology not translated into in vivo analgesic efficacy? Br. J. Pharmacol. 179, 3592–3611 (2022).

12. Yang, J., Xie, Y.-F., Smith, R., Ratté, S. & Prescott, S. A. Discordance between preclinical and clinical testing of Na V 1.7-selective inhibitors for pain. Pain 166, 481–501 (2025).

13. Banh, C., Sic, A. & Knezevic, N. N. Sodium Channel Inhibitors in Clinical Development for Pain Management: A Focused Review. CNS Drugs 40, 165–180 (2026).

14. Rothenberg, M. E. et al. Safety, Tolerability, and Pharmacokinetics of GDC-0276, a Novel Na(V)1.7 Inhibitor, in a First-in-Human, Single- and Multiple-Dose Study in Healthy Volunteers. Clin. Drug Investig. 39, 873–887 (2019).

15. Deng, L. et al. Nav1.7 is essential for nociceptor action potentials in the mouse in a manner independent of endogenous opioids. Neuron 111, 2642–2659.e13 (2023).

16. Mulcahy, J. V. et al. ST-2560, a selective inhibitor of the Na(V)1.7 sodium channel, affects nocifensive and cardiovascular reflexes in non-human primates. Br. J. Pharmacol. 181, 3160–3171 (2024).

17. Regan, C. P. et al. Autonomic Dysfunction Linked to Inhibition of the Na(v)1.7 Sodium Channel. Circulation 149, 1394–1396 (2024).

18. Kim, J. S. et al. Role of Na(V)1.7 in postganglionic sympathetic nerve function in human and guinea-pig arteries. J. Physiol. 602, 3505–3518 (2024).

19. Rush, A. M. et al. A single sodium channel mutation produces hyper- or hypoexcitability in different types of neurons. Proc. Natl. Acad. Sci. U. S. A. 103, 8245–8250 (2006).

20. Drissi, I., Woods, W. A. & Woods, C. G. Understanding the genetic basis of congenital insensitivity to pain. Br. Med. Bull. 133, 65–78 (2020).

21. Dib-Hajj, S. D., Yang, Y., Black, J. A. & Waxman, S. G. The Na(V)1.7 sodium channel: from molecule to man. Nat. Rev. 14, 49–62 (2013).

22. Djouhri, L. et al. The TTX-resistant sodium channel Nav1.8 (SNS/PN3): expression and correlation with membrane properties in rat nociceptive primary afferent neurons. J. Physiol. 550, 739–752 (2003).

23. Akopian, A. N., Sivilotti, L. & Wood, J. N. A tetrodotoxin-resistant voltage-gated sodium channel expressed by sensory neurons. Nature 379, 257–262 (1996).

24. Renganathan, M., Cummins, T. R. & Waxman, S. G. Contribution of Na(v)1.8 sodium channels to action potential electrogenesis in DRG neurons. J. Neurophysiol. 86, 629–640 (2001).

25. Rush, A. M., Cummins, T. R. & Waxman, S. G. Multiple sodium channels and their roles in electrogenesis within dorsal root ganglion neurons. J. Physiol. 579, 1–14 (2007).

26. Jones, J. et al. Selective Inhibition of Na(V)1.8 with VX-548 for Acute Pain. N. Engl. J. Med. 389, 393– 405 (2023).

27. Osteen, J. D. et al. Pharmacology and Mechanism of Action of Suzetrigine, a Potent and Selective Na(V)1.8 Pain Signal Inhibitor for the Treatment of Moderate to Severe Pain. Pain Ther. 10.1007/s40122-024-00697-0 (2025) doi:10.1007/s40122-024-00697-0.

28. Stewart, R. G. et al. Modulation of human dorsal root ganglion neuron firing by the Nav1.8 inhibitor suzetrigine. Proc. Natl. Acad. Sci. U. S. A. 122, e2503570122 (2025).

29. Uhelski, M. L. et al. Suzetrigine (VX-548) exhibits activity-dependent effects on human dorsal root ganglion neurons with differential pain etiology. Pain 167, 1430–1439 (2026).

30. Fujita, A. et al. Modulation of human dorsal root ganglion neuron excitability by Nav1.7 inhibition. Preprint at 10.64898/2026.03.26.714428 (2026).

31. Alexandrou, A. J. et al. Subtype-Selective Small Molecule Inhibitors Reveal a Fundamental Role for Nav1.7 in Nociceptor Electrogenesis, Axonal Conduction and Presynaptic Release. PloS One 11, e0152405 (2016).

32. Payne, C. E. et al. A novel selective and orally bioavailable Nav 1.8 channel blocker, PF-01247324, attenuates nociception and sensory neuron excitability. Br. J. Pharmacol. 172, 2654–2670 (2015).

33. Marx, I. E. et al. Sulfonamides as Selective Na(V)1.7 Inhibitors: Optimizing Potency and Pharmacokinetics to Enable in Vivo Target Engagement. ACS Med. Chem. Lett. 7, 1062–1067 (2016).

34. Zhang, X., Hartung, J. E. & Gold, M. S. Persistent (Na v 1.9) sodium currents in human dorsal root ganglion neurons. Pain 166, 448–459 (2025).

35. Fox, A. P., Nowycky, M. C. & Tsien, R. W. Single-channel recordings of three types of calcium channels in chick sensory neurones. J. Physiol. 394, 173–200 (1987).

36. Nowycky, M. C., Fox, A. P. & Tsien, R. W. Three types of neuronal calcium channel with different calcium agonist sensitivity. Nature 316, 440–443 (1985).

37. Fox, A. P., Nowycky, M. C. & Tsien, R. W. Kinetic and pharmacological properties distinguishing three types of calcium currents in chick sensory neurones. J. Physiol. 394, 149–172 (1987).

38. Regan, L. J., Sah, D. W. & Bean, B. P. Ca2+ channels in rat central and peripheral neurons: high-threshold current resistant to dihydropyridine blockers and omega-conotoxin. Neuron 6, 269–280 (1991).

39. Mintz, I. M., Adams, M. E. & Bean, B. P. P-type calcium channels in rat central and peripheral neurons. Neuron 9, 85–95 (1992).

40. Hartung, J. E. et al. Voltage-gated calcium currents in human dorsal root ganglion neurons. Pain 163, e774–e785 (2022).

41. Chemin, J. et al. Functional expression of the T-type Cav3.2 calcium channel in female and male human dorsal root ganglion neurons. Brain J. Neurol. 149, 680–694 (2026).

42. Roza, C. & Bernal, L. Electrophysiological characterization of ectopic spontaneous discharge in axotomized and intact fibers upon nerve transection: a role in spontaneous pain? Pflugers Arch. 474, 387–396 (2022).

43. Walters, E. T. Fundamental electrophysiological mechanisms for driving ongoing pain found in human nociceptors. Pain 167, 747–748 (2026).

44. North, R. Y. et al. Electrophysiological Alterations Driving Pain-Associated Spontaneous Activity in Human Sensory Neuron Somata Parallel Alterations Described in Spontaneously Active Rodent Nociceptors. J. Pain 23, 1343–1357 (2022).

45. Odem, M. A. et al. Isolated nociceptors reveal multiple specializations for generating irregular ongoing activity associated with ongoing pain. Pain 159, 2347–2362 (2018).

46. Tian, J., Bavencoffe, A. G., Zhu, M. X. & Walters, E. T. Readiness of nociceptor cell bodies to generate spontaneous activity results from background activity of diverse ion channels and high input resistance. Pain 165, 893–907 (2024).

47. Liss, B. & Striessnig, J. The Potential of L-Type Calcium Channels as a Drug Target for Neuroprotective Therapy in Parkinson’s Disease. Annu. Rev. Pharmacol. Toxicol. 59, 263–289 (2019).

48. Shiers, S., Saad Yousuf, M., Mwirigi, J., Cervantes, A. & Price, T. Human Ganglia and Spinal Cord Tissue Procurement from Organ Donors and Tissue Quality Assessment v1. Preprint at 10.17504/protocols.io.kqdg32qr1v25/v1 (2024).

49. Saad Yousuf, M., Mwirigi, J., Mancilla Moreno, M., Schackmuth, M. & Price, T. Dissociating and culturing human dorsal root ganglia neurons v1. Preprint at 10.17504/protocols.io.kxygxyd64l8j/v1 (2024).

50. Lesnak, J. B. et al. An improved preservation method for human dorsal root ganglion neurons enables wider access to human molecular pain neuroscience. *Cell Rep*. Methods 6, 101412 (2026).

51. Vaelli, P. et al. State-dependent inhibition of Nav1.8 channels by VX-150 and VX-548. Mol. Pharmacol. MOLPHARM-AR-2024-000944 (2024) doi:10.1124/molpharm.124.000944.

